# AAV9P31 enables efficient brain transduction in B6C3 mice by systemic intravenous administration

**DOI:** 10.64898/2026.12.28.777033

**Authors:** Matthew J. Rodriguez, Bing Wang, Cheng Xu, Jiantao Zhang, Sophie Cleland, Kimberly Cruz, Dillon Hoopes, Qizhao Wang, Daozhan Yu, Wanli Smith, Mali Jiang

## Abstract

Adeno-associated viruses (AAVs) are widely used vectors for *in vivo* transgene delivery. A broad repertoire of natural and engineered AAV capsids allows precise, tissue-specific gene transduction. However, achieving efficient central nervous system (CNS) transduction following systemic administration remains a significant challenge in preclinical studies, particularly in mice with the B6C3 genetic background. By screening an AAV capsid library, we identified AAV9P31, an engineered capsid derived from the AAV9 serotype, that efficiently crosses the blood-brain barrier (BBB) and transduces neurons after tail-vein injection in B6C3 mice. AAV9P31 therefore represents a promising tool for genetic manipulations in various CNS-disease mouse models based on this genetic background.

**Graphical Abstract:** Created in BioRender. Rodriguez M (2026)

https://app.biorender.com/citation/6b2aa61cff4bc3f13614c1f9

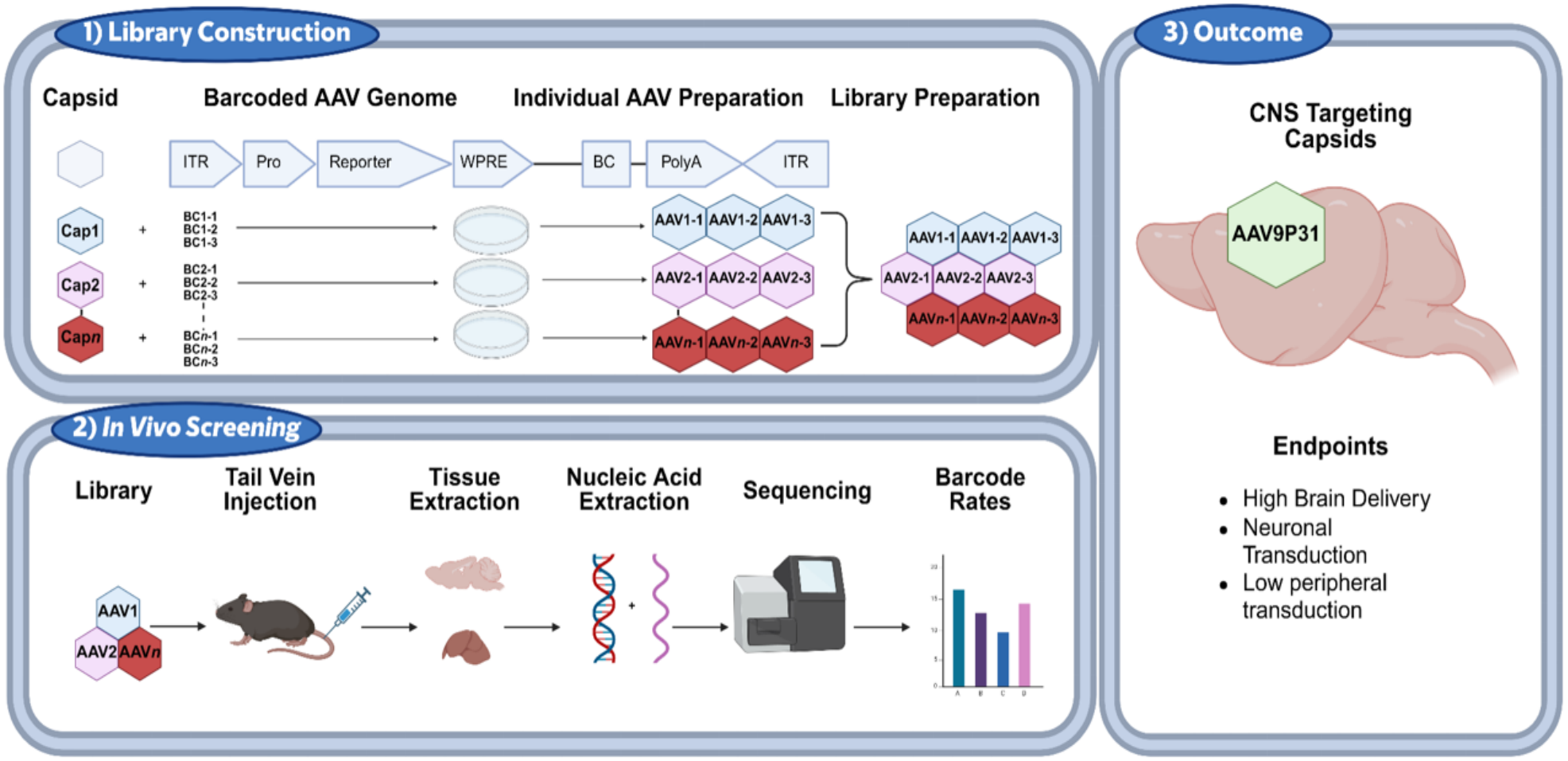

## Introduction

Adeno-associated viruses (AAVs) are increasingly used for gene delivery in biomedical research and clinical applications. To date, over 11 AAV-based gene therapies have received regulatory approval from the U.S. Food and Drug Administration (FDA).^1,2^ AAV vectors are attractive for gene delivery due to their broad tissue tropism, relatively low immunogenicity, and long-term transgene expression.^3^ Despite these advances, efficient delivery of genetic payloads into the CNS of mice remains a major challenge, particularly in preclinical mouse models. Direct CNS administration, such as intracerebroventricular (i.c.v.) injection, can bypass the blood–brain barrier (BBB) but requires invasive surgical procedures that are technically demanding, carry inherent risks, and can induce inflammation, which may introduce a confounding variable that is difficult to control.^4^

An ideal alternative way would be to deliver the genetic payload via the circulation, enabling vectors carrying genes of interest to cross the BBB. Intravenous (i.v.) injection via the tail vein offers a minimally invasive approach; however, its effectiveness depends on the ability of the viral capsid to cross the BBB and transduce resident CNS cells. Several AAV9-based capsids have been reported to cross the BBB in certain mouse strains, leading to AAV9 being regarded as the “gold standard” for CNS transduction.^5^ However, their transduction efficiency varies considerably across mouse genetic backgrounds, presenting a significant challenge for CNS-targeted gene delivery in B6C3 mice. For example, AAV-PHP.eB effectively transduces the CNS in C57BL/6J mice following intravenous delivery, but fails to do so in B6C3 mice.^5^ B6C3F1 mice, first-generation hybrids of C57BL/6J females and C3H/HeJ males, combine genetic heterozygosity with relatively uniform phenotypic characteristics, making them valuable models for reproducible preclinical research.^6^ Therefore, identifying AAV capsids that efficiently transduce the CNS in B6C3F1 mice is essential to expand gene delivery applications in disease models with this genetic background.

To address this challenge, we screened an AAV capsid library generated using the ATHENA-I platform (AAVnerGene), which employs capsid engineering and selection strategies to identify novel AAV variants with tissue-specific tropism. Through this screening, we identified AAV-9P31, an engineered derivative of AAV9, that demonstrates robust transduction of neurons in B6C3F1 mice following systemic administration. It achieves approximately 20–40% neuronal transduction following intravenous delivery. These findings establish AAV9P31 as a promising vector for noninvasive CNS-targeted gene delivery and provide a valuable tool for genetic manipulation in neurological disease models with the B6C3 genetic background.

## Results

### AAV Capsid Library Screening revealed AAV9P31 as the most effective systemic CNS transducer

To determine which capsid type would be an effective CNS transducer following systemic administration in B6C3F1 mice, we screened a barcoded AAV capsid library. Each AAV capsid variant was assigned at least three unique DNA barcodes, incorporated into separate vector genomes encoding the same reporter gene under the control of a ubiquitous CAG promoter.

The DNA barcodes were positioned between the woodchuck hepatitis virus posttranscriptional regulatory element (WPRE) and the bovine growth hormone polyadenylation signal (bGH polyA). Each capsid variant was produced by co-transfecting its corresponding capsid plasmid with the assigned barcoded vector plasmids, generating an AAV pool containing uniquely barcoded genomes for each capsid.

Following systemic administration, DNA barcodes were quantified by next-generation sequencing (NGS) to assess the relative CNS transduction efficiency of individual capsid variants. The fold enrichment of DNA barcodes for the top 10 AAV capsids is shown in Fig. 1A. Corresponding RNA expression is presented for the same capsids in Fig. 1B. Our results indicated that AAV9P31 is the most effective capsid from the library for both CNS gene transduction and transgene expression. While several other capsids were capable of transducing the CNS, their corresponding transgene expression levels were substantially lower. For example, AAV9-F exhibited DNA barcode enrichment comparable to AAV9P31, but markedly reduced RNA expression, highlighting the importance of evaluating both vector delivery and functional transgene expression when selecting capsids for CNS applications. Although less efficient than AAV9P31, PHP.eB, PHP.C2, and PHP.B also exhibited enhanced transduction efficiency compared with AAV9 in B6C3F1 brain.

**Figure 1.**
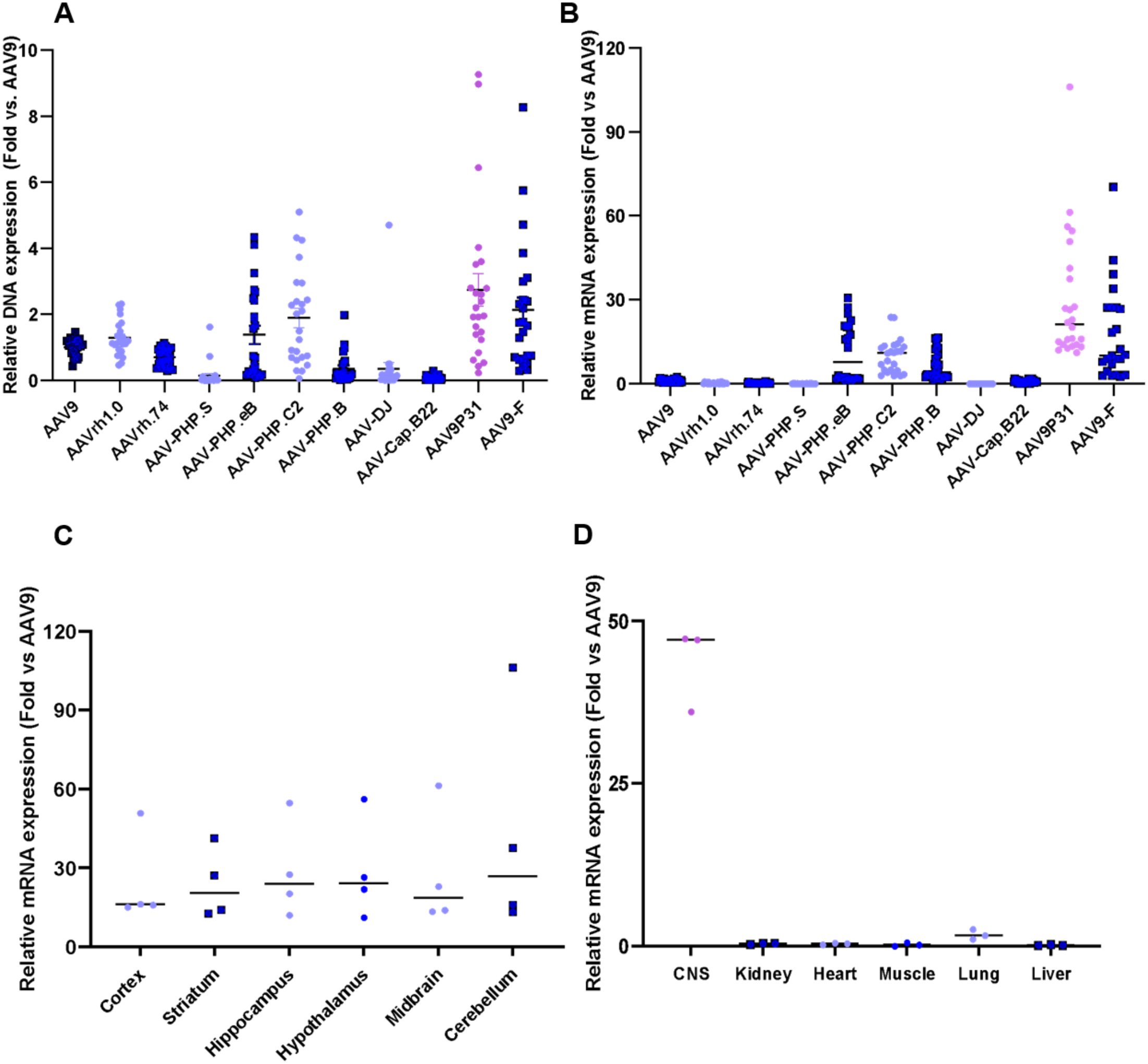
AAV Capsid Library Screening identifies AAV9P31 as an efficient vector for systemic brain transduction in B6C3 mice. Four 8-week-old male B6C3 mice received a 50 µl tail vein injection of the pooled AAV capsid screening library. Fold changes in DNA (A) and RNA (B) relative to AAV9 input for the top capsids are shown post-injection at 2 weeks. Additionally, RNA expression in various CNS regions (C) and in peripheral tissues relative to the CNS (D) is shown.

Further, we assessed AAV9P31 mRNA expression across different brain regions (Fig. 1C) and peripheral tissues (Fig. 1D). Notably, AAV9P31 exhibited strong CNS selectivity, with minimal expression in peripheral organs, particularly the liver, thereby reducing potential off-target side effects. As the AAV capsid library screening employed a ubiquitous CAG promoter, these findings suggest that the preferential CNS expression of AAV9P31 is primarily associated with its favorable CNS-targeting properties rather than tissue-specific promoter activity. Together, these results identify AAV9P31 as a promising capsid for systemic CNS gene delivery in B6C3F1 mice, combining efficient CNS transduction with limited peripheral transgene expression and potentially reduced off-target effects.

### AAV9P31 mediates widespread neuronal transduction across multiple brain regions following intravenous injection

Following identification of AAV9P31 as the lead capsid, we evaluated its ability to transduce neurons throughout the brain by intravenously injecting AAV9P31 carrying an EGFP transgene under the control of the synapsin promoter (AAV9P31-Syn-EGFP). Sagittal brain sections collected at two and eight weeks post-injection revealed widespread neuronal transduction across multiple brain regions, with diverse neuronal populations being targeted (Fig. 2A-B).

**Figure 2.**
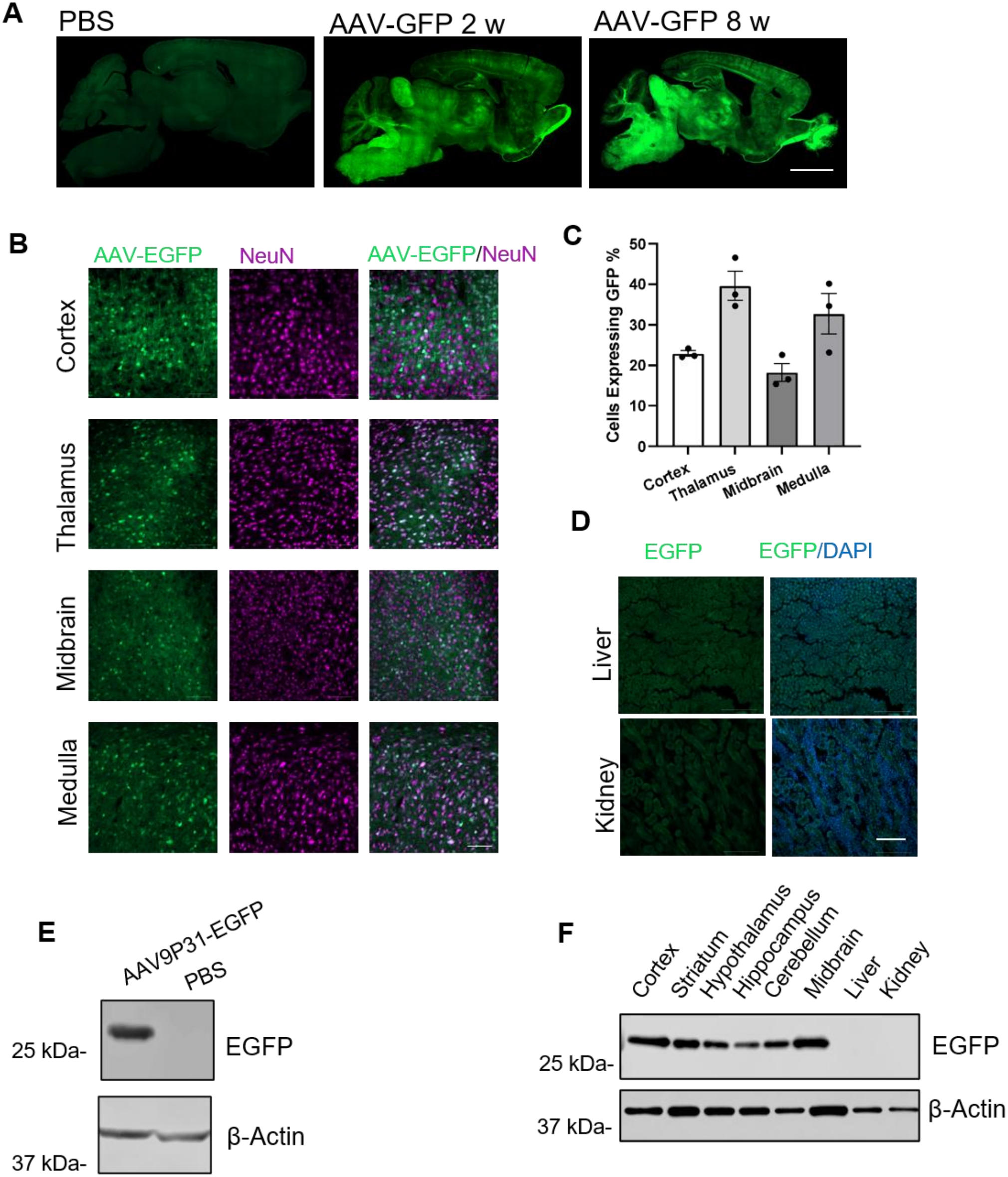
AAV9P31 can transduce multiple brain regions following intravenous injection. Four male B6C3 mice were injected with a final dose of 5x10^11^vg AAV9P31-Syn-EGFP and three control mice were injected with an equal volume of PBS. (A) Sagittal sections were collected either two weeks or eight weeks post-injection. Scale bar 2 mm. (B) Representative images of selected brain regions to show transduction efficiency in mice two weeks post-injection, scale bar 100 um. (C) Quantification of the transduction efficiency in selected brain regions two weeks post-injection. (D) Representative images of the liver and kidney two weeks post-injection. Scale bar 200 um. (E) Cortical western blotting of mice injected with either AAV-GFP or PBS. (F) Western blotting of various brain regions and peripheral tissues.

Transduction efficiency was comparable between the two time points, although expression levels increased at eight weeks. Across brain regions, transduction efficiency ranged from approximately 20-40% (Fig. 2B-C).

To assess the brain specificity and potential off-target effects of AAV9P31, liver and kidney tissues were collected at two and eight weeks post-injection, and immunofluorescence staining was performed for GFP (Fig. 2D). No EGFP signal was detected in these peripheral organs, indicating CNS-restricted tropism, and these findings were consistent with our initial capsid screening data in Figure 1D.

To further validate transgene expression, western blot analysis was performed on brain and peripheral tissues. Consistent with the immunofluorescence imaging data, EGFP protein expression was detected exclusively in CNS tissue, but not in the examined peripheral organs (Fig. 2E & 2F). Together, these results demonstrate that systemic administration of AAV9P31-Syn-EGFP achieves widespread and sustained neuronal transduction throughout the brain, with minimal detectable transgene expression in the liver and kidney.

### AAV9P31 mediates neuron-specific transgene expression under the control of the synapsin promoter

In addition to evaluating the transduction efficiency in the brain, we sought to determine whether AAV9P31 carrying a transgene under the control of the neuron-specific synapsin promoter could selectively target neurons. As shown in Fig.3, EGFP expression was predominantly observed in NeuN-positive neurons, with minimal co-localization with markers of non-neuronal cell types, including microglia (IBA1) and astrocytes (GFAP). These findings indicate that the synapsin promoter drives neuron-selective transgene expression following AAV9P31-mediated delivery. We further examined neuronal subtypes that are particularly vulnerable in neurodegenerative disorders. Immunofluorescence analysis revealed robust EGFP expression in tyrosine hydroxylase (TH)-positive dopaminergic neurons in the Substantia Nigra and DARPP32-positive medium spiny neurons in the Striatum, respectively (Fig. 3D and Fig. 3E). These neuronal populations are selectively affected in Parkinson’s disease and Huntington’s disease. Together, these findings highlight the potential of AAV9P31 for neuron-targeted gene delivery in brain regions relevant to neurodegenerative disorders.

**Figure 3.**
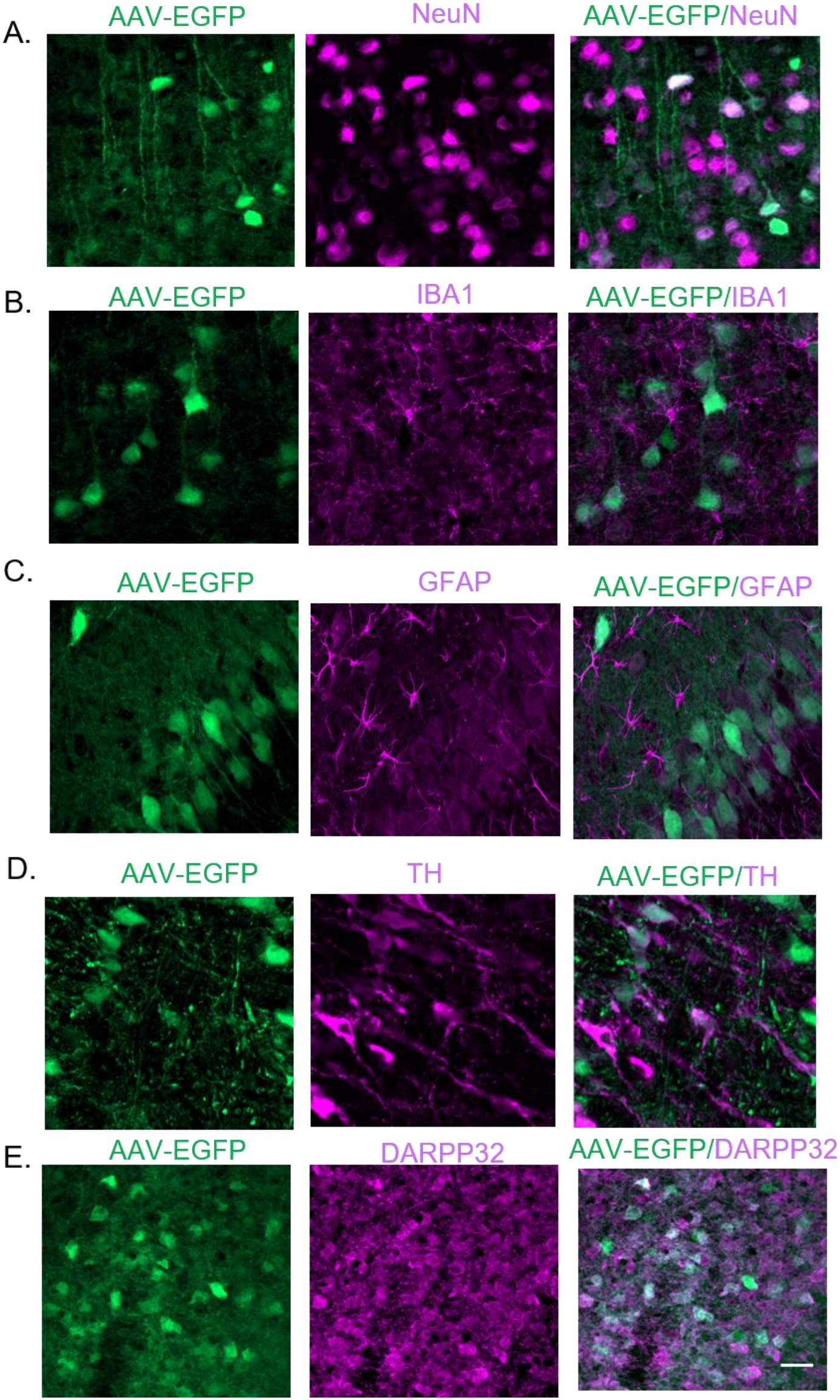
AAV9P31 mediates neuronal transduction under the control of the Synapsin promoter. Representative immunofluorescence images showing GFP expression following intravenous administration of AAV9P31-EGFP under the control of the synapsin promoter. GFP expression was examined in different cell populations using cell type-specific markers: (A) NeuN for neurons, (B) IBA1 for microglia, (C) GFAP for astrocytes, (D) TH for dopaminergic neurons, and (E) DARPP32 for medium spiny neurons, scale bars 20 um.

## Discussion

Numerous AAV vectors have been identified or engineered to cross the BBB, and this greatly facilitates CNS gene delivery across diverse species.^7^ These naturally occurring capsids include AAV9^8^, AAVrh.8^9^, and AAVrh.10.^9^ In addition, extensive capsid engineering efforts have generated variants with enhanced CNS tropism and transduction efficiency. These include several AAV9-derived capsids, AAV-PHP.B^10^, AAVPHP.eB^11^, AAV-F^12^, and AAV9P31.^13^ Collectively, these developments highlight substantial progress in engineering AAV vectors for CNS gene delivery. However, the efficiency of BBB crossing and CNS transduction varies considerably depending on the capsid, host species, and genetic background, underscoring the need to identify capsids optimized for specific experimental models.

Among naturally occurring AAV serotypes, AAV9 has been extensively investigated for systemic CNS gene delivery. AAV9 crosses the BBB by binding to terminal N-linked galactose receptors.^14^ Following systemic administration, AAV9 can transduce neurons and astrocytes in mice^8^, mini-pigs^15^, and cynomolgus macaques.^16^ Despite its broad transduction capabilities, AAV9 has several limitations, particularly its substantial peripheral organ tropism following systemic administration. Studies in nonhuman primates have demonstrated increased peripheral tissue transduction with escalating AAV9 doses^17^ (NHPs), while severe hepatotoxicity has been reported following administration of an engineered AAV9 variant in porcine models.^18^ These findings highlight the challenges of achieving efficient CNS delivery while minimizing peripheral exposure and potential toxicity. In the present study, AAV9 served as a reference capsid for comparing vector genome delivery and transgene expression among the capsids evaluated in B6C3F1 mice. Although AAV9 is widely used as the “gold standard” for CNS delivery, its efficiency following systemic administration remains limited in certain genetic backgrounds. Our findings further demonstrate the importance of capsid selection for achieving efficient CNS transduction in B6C3F1 mice. Notably, the identification of AAV9P31 as a highly effective CNS-transducing capsid highlights the potential of engineering AAV9-derived variants to overcome strain-dependent limitations in systemic gene delivery. These results support the continued development of engineered AAV capsids to improve CNS transduction efficiency and expand their applications in preclinical models of neurological diseases.

AAVrh.8 and AAVrh.10 are AAV serotypes derived from rhesus macaques. While the exact mechanisms underlying their BBB penetration remain poorly understood, both capsids have demonstrated the ability to cross the BBB following systemic administration. AAVrh.8 has been shown to cross the BBB in adult C57BL/6 mice^9^, whereas AAVrh.10 can cross the BBB in adult^9^, neonatal C57BL/6 mice, and marmosets.^9^ In our screen of B6C3F1 mice, we found that AAVrh.10 exhibited approximately 30% greater BBB transduction than AAV9. However, despite its higher transduction efficiency, transgene expression was substantially lower, reaching only about 27% of AAV9 levels (Fig. 1A & B). These findings suggest that enhanced BBB penetration does not necessarily translate into greater transgene expression in the brain.

In addition to naturally occurring AAV serotypes, there are engineered capsids that have been developed to enhance CNS transduction. Among the AAV9-derived capsids included in our screen, AAV-PHP.B has been extensively investigated for its ability to cross the BBB. AAV-PHP.B CNS transduction efficiency is largely dependent on LY6A receptor expression on the brain endothelial cells^19^, resulting in substantial strain-dependent differences in transduction following systemic administration. Efficient CNS transduction has been reported in mouse strains expressing LY6A, including C57Bl/6J^20^, FVB/NJ^20^, DBA/2J^20^, 129S1^20^, AKR/J^20^, and CD-1^20^. In contrast, strains with low LY6A expression, such as BALB/cJ, exhibit poor CNS transduction following systemic AAV-PHP.B administration.^20^ Similarly, AAV-PHP.B has very low CNS transduction after systemic administration in NHPs including rhesus macaques^21^, highlighting the species-specific limitations of this capsid. In our study, we found that AAV-PHP.B had approximately 35% of BBB transduction efficiency of AAV9 but achieved nearly sixfold higher transgene expression (Fig. 1A & B). These findings suggest that, despite its lower relative BBB transduction efficiency in B6C3 mice, AAV-PHP.B supports substantially greater transgene expression than AAV9, underscoring the importance of evaluating both CNS delivery efficiency and transgene expression when selecting AAV capsids for neurological applications.

AAV-PHP.eB is a second-generation derivative of AAV-PHP.B^11^ that exhibits similar CNS transduction capabilities and shares key mechanisms of BBB penetration.^19^ Interestingly, it has been shown that in addition to the LY6A receptor being necessary for AAV-PHP.eB BBB penetration, the apolipoprotein E–low-density lipoprotein receptor (ApoE-LDLR) pathway is also critical for transduction.^22^ Mutations in ApoE and LDLR reduce BBB penetration in C57BL/6 mice despite normal LY6A levels, suggesting that multiple pathways contribute to its CNS delivery. More interestingly, depletion of B cells or natural killer (NK) cells enables AAV-PHP.eB to cross the BBB in BALB/c mice, despite their low LY6A expression.^22^ These findings highlight the complex interplay between receptor availability and immune mechanisms in determining AAV-PHP.eB transduction efficiency. Consistent with its enhanced CNS tropism, our findings showed an approximate 37% increase in BBB penetration by AAV-PHP.eB and an approximate 11 times increase in transgene RNA expression in B6C3 mice compared with AAV9 (Fig. 1A & B).

AAV-F is another engineered derivative of AAV9 and has been shown to cross the BBB in C57BL/6 and BALB/c adult mice.^12^ This broader strain compatibility is particularly noteworthy given the strain-dependent limitations of other engineered capsids, especially those in the AAV-PHP family. The ability of AAV-F to transduce the CNS across genetically distinct mouse strains suggests that its BBB penetration might be less dependent on strain-specific factors, making it a potentially valuable capsid for investigating mechanisms underlying differential CNS transduction. In our screening, AAV-F demonstrated particularly promising results, with approximately twofold greater brain vector genome abundance and a 17-fold increase in transgene RNA expression compared with AAV9 (Fig. 1A & B). These findings further support its potential as an efficient CNS gene delivery vector across multiple mouse strains. However, the translational potential of AAV-F remains uncertain, as BBB penetration and widespread brain transduction have not yet been established in nonhuman primates (NHPs), although spinal cord transduction has been reported.^23^ Thus, further investigation is needed to determine whether the enhanced CNS transduction observed in mice can be translated to larger animal models.

Lastly, AAV9P31 is another engineered derivative of AAV9 developed to enhance CNS transduction following systemic administration.^13^ AAV9P31 has been shown to transduce the CNS via systemic injection of C57BL/6 and BALB/c mice.^24^ Unlike AAV-PHP.B and AAV-PHP.eB, which depend primarily on LY6A-mediated transport, AAV9P31 utilizes carbonic anhydrase IV (Car4) as a receptor for BBB penetration.^13^ Additionally, AAV9P31 has been shown to transduce microglia when the viral cassette includes the woodchuck hepatitis virus posttranscriptional regulator element (WPRE) and miRNA target sequences (miR.Ts).^25^ Despite its promising performance in mice, AAV9P31 exhibits limited BBB penetration in rats and cynomolgus macaques.^24^ These findings highlight the species-dependent nature of AAV9P31 transduction and the challenges associated with translating mouse-optimized capsids to larger animal models. In our study, we found that AAV9P31 was the most effective capsid in transducing the CNS via systemic injection. It showed an almost three-fold increase in transgene delivery and an approximate 30-fold increase in transgene expression compared to AAV9 (Fig. 1A & B). These results identify AAV9P31 as a particularly promising vector for CNS gene delivery in mice with a B6C3 genetic background.

The superior CNS transduction efficiency of AAV9P31 in B6C3 mice has important implications for preclinical studies of neurodegenerative diseases. Several widely used mouse models of Huntington’s disease^26^, Alzheimer’s Disease^27^, Parkinson’s Disease^28^, and ALS^29^ are maintained on or have been studied using B6C3 genetic backgrounds. Understanding and developing treatments for neurodegenerative diseases is a uniquely difficult task as the BBB prevents many small molecules, biologics, and gene-based therapeutics from reaching the CNS, limiting non-invasive genetic modification of brain cells.^30^ AAV vectors offer a promising strategy to overcome this barrier because of their ability to transduce diverse cell populations, relatively low immunogenicity, and capacity for long-term transgene expression.^3^

Although the limited transduction efficiency of AAV9P31 in nonhuman primates currently restricts its direct clinical applicability, understanding its CAR4-dependent mechanism of BBB penetration may inform the rational design of next-generation AAV capsids with improved cross-species CNS tropism. Further characterization of receptor interactions and species-specific determinants of transduction could facilitate the development of vectors capable of efficient systemic CNS delivery in humans. Ultimately, such advances could facilitate earlier intervention in congenital neurological disorders and reduce the need for invasive intracranial neurosurgery.

## Materials and Methods

### Mice

B6C3F1 mice were purchased from The Jackson Laboratory and were accommodated in a controlled environment with a 12-hr light/dark cycle in accordance with the Johns Hopkins School of Medicine Animal Care and Use Committee requirements. Animals had unrestricted access to food and water.

### Generation of Capsid Library and Screening Results Analysis

The AAV Capsid Library screened in this study contained the expression cassette AAV-CAG-EGFP-WPRE-BCs-bGHpolyA. The CAG promoter is a ubiquitous promoter known to drive robust transgene expression across a broad range of cell types. EGFP served as a reporter gene to identify transgene-expressing cells. In addition, the WPRE enhancer and bGHpolyA sequence stabilize mRNA and enhance EGFP expression. “BCs” stands for the barcoded genome to enable capsid-specific identification and quantification.

Each capsid is associated with three different DNA barcoded genomes carrying the same reporter gene. This sequence is placed between the WPRE and bGHpolyA sequences.

Barcodes are designed as (N)12-ACGGAAATACGATGTCGGGA-(N)12. The use of three independent barcodes per capsid minimized barcode-specific variability and improved the reliability of capsid quantification. In addition to DNA barcode analysis, transcribed barcodes could also be analyzed to understand the transcriptional activity of AAV genomes in specific cell types. Each AAV was produced in HEK 293T cells and purified using two rounds of Cesium Chloride purification. Viral genome titers were determined individually using qPCR. Equal amounts of virus were pooled together to generate the final library. Following administration of the pooled library, DNA and RNA were isolated from the collected tissues for barcode analysis. Next Generation Sequencing (NGS) was performed to quantify capsid-associated DNA barcodes and their corresponding RNA transcripts. DNA barcode abundance was used to assess the relative distribution of AAV genomes across tissues, whereas RNA barcode abundance was used to evaluate transgene transcriptional activity.

### Intravenous Tail Vein Injection

For AAV capsid library screening, three eight-week-old male mice received 50 µL of the pooled AAV capsid library via intravenous tail vein injection. Two weeks after injection, the mice were euthanized, and various brain regions and peripheral organs were collected and preserved in TRIzol reagent for subsequent DNA and RNA extraction and barcode analysis.

For subsequent characterization of the AAV9P31 capsid, eight-week-old male mice received a single intravenous tail vein injection of AAV9P31-Syn-GFP at a dose of 5x10^11^ vector genomes(vg) per mouse. Mice were then housed for two or eight weeks with ad libitum access to food and water before tissue collection and analysis.

### Immunofluorescence staining of mouse tissue

Transcardial perfusion was performed with PBS to remove circulating blood, followed by collection of brain and peripheral tissues. Brains were dissected to separate the left and right hemispheres. One hemisphere was fixed in 4% paraformaldehyde (PFA) at 4°C overnight for immunofluorescence staining, while the other half was dissected into individual brain regions and used for western blotting. PFA-fixed brain tissues were then transferred to 30% sucrose solution in PBS at 4°C for at least 24 h prior to sectioning. Brain tissues were cut into 40 µm sagittal sections and peripheral tissues were cut into 20 µm slices using the Leica CM1950 Cryostat.

Free-floating brain sections were blocked for 1hr at room temperature in blocking buffer consisting of 0.2% Triton X-100 and 5% Goat Serum in PBS. Sections were then incubated with primary antibodies diluted in blocking buffer for NeuN (1:100, Cell Signaling Technology), GFAP (1:100, Synaptic Systems), IBA1 (1:100, Synaptic Systems), Tyrosine Hydroxylase (1:1000, Thermofisher), and DARPP32 (1:100, Millipore Sigma) overnight at 4°C. The following day, sections were washed three times for 10 min each with PBS. They were then incubated for 1 hour at room temperature in secondary antibody diluted in blocking buffer (1:500).

Sections were then washed three times with PBS and incubated for 10 minutes in Hoechst nuclear stain (1:3000) in distilled water. Finally, sections were mounted on microscope slides and coverslips were applied using Fluoromount aqueous mounting solution (Millipore-Sigma).

Fluorescent images were captured on a Zeiss Axio Observer microscope. Quantification analysis was performed manually by counting immunopositive cells using the Zeiss Zen software. High-resolution confocal images were captured on the Zeiss LCM 800 GAasp confocal microscope to assess cellular marker expression and distribution. GFP fluorescence was detected directly. Transduction efficiency was calculated by the percentage of GFP-positive cells among NeuN-positive neurons. For quantification of transduction efficiency, three mice were analyzed, with at least three tissue sections per animal and at least three randomly selected imaging fields per section, yielding a total of 12 -17 fields per animal and 41 fields total. Tissue sections were selected from anatomically matched levels across all animals to ensure consistency in regional sampling. Data were averaged across fields and sections to obtain a single mean value for each animal (n = 3 mice per group).

Peripheral sections underwent the same staining protocol as brain sections, particularly for GFP detection.

### Western blot analysis of mouse tissues

Mouse tissues were collected following transcardial perfusion with PBS and were processed for Western blotting. Tissues were lysed in RIPA buffer supplemented with protease inhibitor cocktail (1:100, Sigma). Tissues were then homogenized by sonication for at least 1 minute using an ultrasonic probe set to 20Hz. The samples were then centrifuged to collect the soluble protein fraction, and protein concentration was subsequently quantified using the BCA assay. Samples were prepared with 50μg of protein and run on a 4-12% Bis-Tris gel. Samples were transferred to a PVDF membrane overnight at 20V constant voltage. Membranes were then incubated with primary antibodies for GFP (1:1000, Cell Signaling Technology) and β-Actin (1:5000, Sigma-Aldrich) overnight. The following day, membranes were washed three times for 10 minutes each with 1X TBS supplemented with 1% Tween-20 (TBST). Secondary antibody diluted 1:2000 for either mouse (Cytivia) or rabbit (Cell Signaling Technology) linked to HRP was added for 1 hour at room temperature and subsequently washed three times with TBST. ThermoFisher SuperSignal West Pico (ThermoFisher) HRP substrate was added to membranes, and blots were imaged on the Licor Odyssey Fc imaging system.

### Statistical analysis

Statistical analyses and graph generation were performed using GraphPad Prism version 10 (GraphPad Software, San Diego, CA). Data are presented as scatter plots with individual data points representing biological replicates (one mouse per data point). Horizontal bars indicate the group means, and error bars represent the standard error of the mean (SEM).

### Data Availability Statement

All data are available from the corresponding authors upon reasonable request.

## Acknowledgements

This work was supported by NINDS grants NS129563 (M.J.) and NS119208 (W.W.S.).

## Author Contributions

BW, CX, JZ, QW, and DY generated the capsid library and performed sequencing on tissue samples. MR, SC, KC, and DH performed western blotting, immunofluorescence, and data analysis. MJ and MR designed experiments. WS contributed to interpretation of the data. MR and MJ wrote the manuscript. WS, BW, and QW critically reviewed the manuscript.

